# A vibrotactile stimulation chamber for awake rats

**DOI:** 10.64898/2026.12.14.774005

**Authors:** R. J. F. Sørensen, Maja C. Damgaard, Hangjing Gu, Peter A. Tass, Rune W. Berg

## Abstract

**Background:** Vibrotactile coordinated reset (vCR) delivers patterned 250 Hz stimuli to the fingertips and has shown clinical feasibility in Parkinson’s disease, motivating direct recordings of neuronal responses to these stimuli in awake animals.

**New method:** We built a vibrotactile chamber with a triaxial accelerometer synchronized to electrophysiological recordings. Under a static rat-cadaver load, we characterized displacement, spatial uniformity, and total harmonic distortion (THD) at 64, 128, and 250 Hz. We measured 250 Hz burst dynamics and separation and tested the chamber in one awake rat.

**Results:** At 250 Hz, mean peak-to-peak vertical displacement across the four bolted positions ranged from 0.60 to 44.19 µm (spatial coefficient of variation 4.5–6.7%). Lateral displacement averaged 8.5– 8.6% of vertical displacement. Mean THD ranged from 0.26% to 0.47% at drive settings 3–61. In the awake rat, waveforms closely matched calibration, mean THD was ≤0.42%, and mean time to below 5% residual acceleration was 107–110 ms after burst offset. Across 91 units, stimulation and baseline waveforms had a median amplitude ratio of 1.00 and a median correlation of 0.99. At the highest setting, common-median referencing reduced the 250 Hz power increase from 3.1 to 0.5 dB.

**Comparison with existing methods:** Existing rodent tactile electrophysiology setups often use anesthesia or head fixation. This chamber pairs temporally patterned 250 Hz whole-platform stimulation with synchronized platform accelerometry and Neuropixels 2.0 recordings in unrestrained rats.

**Conclusions:** The chamber provides a calibrated method for investigating neuronal responses to vibrotactile stimuli in awake rats.

## 1. Introduction

Vibrotactile coordinated reset (vCR) delivers patterned 250 Hz stimuli to the fingertips to counteract pathological neuronal synchrony in Parkinson’s disease [4, 8, 10, 16]. Computational models support this mechanism [10, 11], and improvements in motor function [10, 14] and reductions in resting EEG high-beta power [10] are consistent with it. Direct recordings of central neuronal responses would complement these findings.

In rodents, multi-whisker arrays and piezoelectric limb actuators deliver calibrated tactile stimuli to individual sites during recordings under anesthesia or head fixation [3, 5, 7]. In freely moving mice, accelerometry has linked manually generated surface vibrations to dorsal root ganglion activity [17]. Chronic implants permit single-unit recordings during natural movement in rats [1, 6**? ?**]. Relating neural activity to the delivered stimulus requires measuring the timing and amplitude of platform motion during recording. Here we describe a chamber designed to deliver 250 Hz vibrotactile stimuli. Under a static rat-cadaver load, we characterized vertical and lateral displacement, spatial uniformity, and total harmonic distortion of acceleration across drive settings at 64, 128, and 250 Hz. At 250 Hz, we also measured single-burst timing and residual motion between successive bursts. In one awake rat, we synchronized triaxial platform accelerometry with Neuropixels 2.0 recordings to compare platform motion with the cadaver calibration and assess neural recording quality during stimulation.

## 2. Materials and Methods

### 2.1. Vibrotactile chamber

We built the chamber around four actuators (TEBM65 C20F-8, Tectonic Elements) mounted on cylindrical risers on an aluminum baseplate. We epoxied spacers to each actuator membrane and bolted a 3 mm carbon-fiber laminate, with stiffening reinforcements, to the spacers. A 10 mm transparent polymethyl methacrylate (PMMA) plate covered the central cutout in the carbon-fiber laminate and formed the animal contact surface.

Adjustable supports held an open-topped polycarbonate enclosure (250 × 120 mm inner footprint, 300 mm walls) clear of the vibrating platform. The enclosure allowed an adult Long-Evans rat to rear and groom while limiting movement to about one step in any direction (Figure 1a, b).

**Figure 1:**
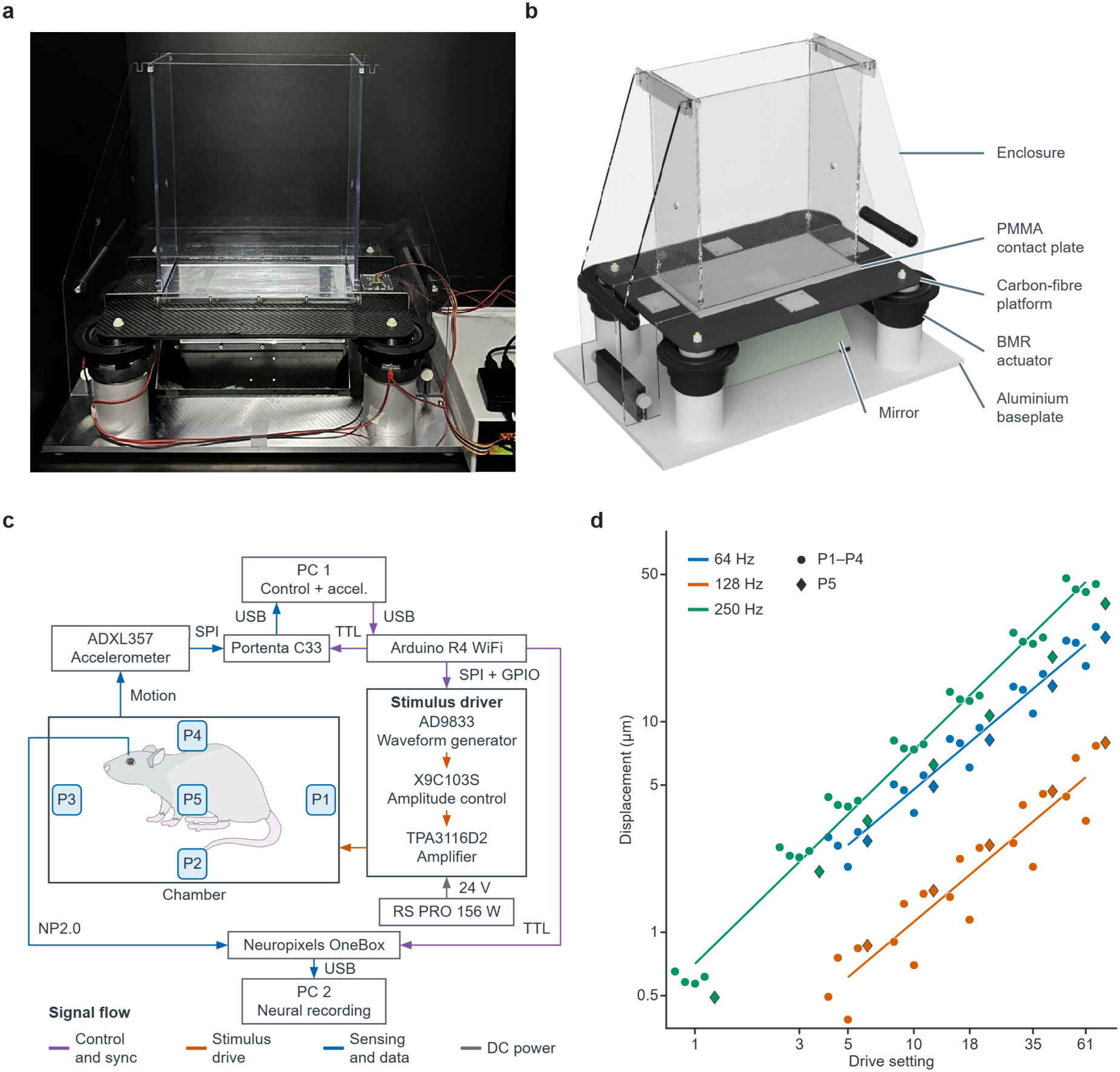
Chamber design, signal flow, and amplitude calibration. **a**, Assembled chamber. **b**, CAD view of the assembly showing the enclosure, PMMA contact plate, carbon-fiber platform, actuators, aluminum baseplate, and mirror for the ventral view. **c**, Stimulus control, acceleration data stream, and neural recording. PC 1 controls stimulation and records acceleration; PC 2 records Neuropixels 2.0 (NP2.0). Shared TTL signals synchronize acquisition and commanded stimulus timing between the Portenta C33 and Neuropixels OneBox. P1–P5 show accelerometer positions. **d**, Peak-to-peak vertical displacement versus drive setting at 64, 128, and 250 Hz (log–log scale). Each point shows the mean of five 1 s calibration bursts under a 370 g rat-cadaver load, measured sequentially with one accelerometer bolted at P1–P4 (circles) and taped at the center of the PMMA plate (P5, diamonds). Solid lines show power-law fits to the P1–P4 means. Drive settings 1 and 3 are omitted at 64 and 128 Hz.

### 2.2 Signal generation and amplitude control

The control computer (PC 1) sent start and stop commands over USB to a stimulus microcontroller (UNO R4 WiFi, Arduino), which controlled a waveform generator (AD9833) to generate the sinusoidal carrier. Between vibrotactile bursts, the microcontroller held the DAC output at its last value. A digital potentiometer (X9C103S) attenuated the carrier across 100 wiper positions, defining the drive settings, before a 24 V Class-D amplifier (TPA3116D2) drove the four actuators in parallel at fixed gain (Figure 1c).

### 2.3. Sensors and synchronization

We measured platform acceleration with a single triaxial accelerometer (ADXL357, Analog Devices; ±20 *g* range, 1 kHz internal low-pass filter). An acquisition microcontroller (Portenta C33, Arduino) sampled the accelerometer at 4 kHz. During calibration, we moved the sensor between P1–P5, bolting it at P1–P4 and taping it at P5 (Figure 1c). For recordings in the awake rat, we kept it bolted at P1 (Figures 3d and 4b).

Two shared TTL signals gated acquisition and marked stimulus commands (Figure 1c). The acquisition microcontroller logged the stimulus marker with each acceleration sample, and the OneBox ADC sampled it at 30.3 kHz. For each recording, linear regression across paired TTL edges mapped accelerometer timestamps onto the Neuropixels timebase (Figure 4b).

We recorded synchronized lateral and ventral video at 100 frames/s and reviewed it for movement and paw contact (Figures 1b and 4a).

### 2.4. Calibration protocol

First, we calibrated the chamber under a static 370 g rat-cadaver load at each position (P1–P5) across ascending drive settings (1, 3, 5, 10, 18, 35, and 61). At each setting, we delivered five 1 s sinusoidal bursts at each frequency (64, 128, and 250 Hz), with 4 s between bursts. We included 128 and 64 Hz to characterize the response approximately one and two octaves below the 250 Hz design frequency, respectively.

Secondly, we delivered 250 Hz burst trains at drive Settings 3, 18, and 35 to test mechanical separation between bursts (Figure 3b, c). Each train contained six 100 ms bursts separated by a fixed offset-to-onset gap of 27.5, 33.35, 66.67, or 167 ms (five trains per condition, 4 s between trains).

### 2.5. Displacement and spatial uniformity

We calculated displacement on all three axes by integrating the first four fitted acceleration harmonics twice in the frequency domain, using 600–950 ms after TTL onset. We measured the peak-to-peak vertical displacement and the maximum lateral span in the X–Y plane over one cycle. We expressed lateral motion relative to vertical displacement. We averaged the five bursts per position and calculated the mean, SD, and coefficient of variation (CV) across P1–P4 (Table 1 for 250 Hz). We omitted drive settings 1 and 3 at 64 and 128 Hz because displacement was near the noise floor. At each frequency, we fitted a power law to the P1–P4 means versus drive setting by log–log regression (Figure 1d).

**Table 1.**
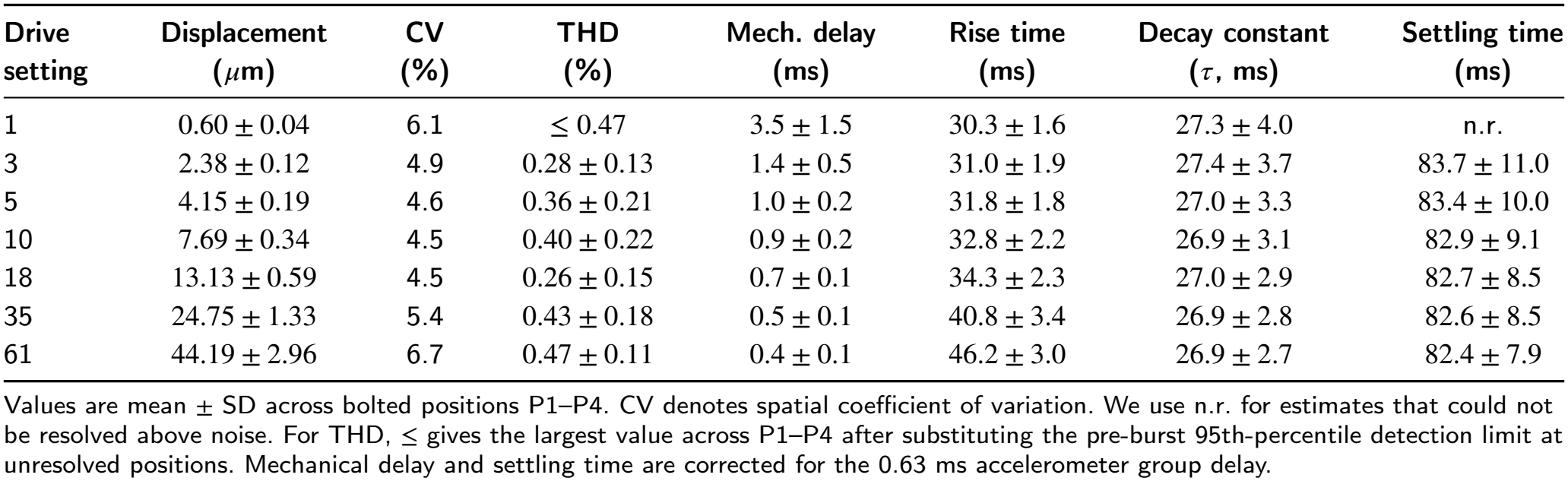
Mechanical performance during 1 s cadaver bursts at 250 Hz.

| **Drive setting** | **Displacement<br>(*μ*m)** | **CV<br>(%)** | **THD<br>(%)** | **Mech. delay<br>(ms)** | **Rise time<br>(ms)** | **Decay constant<br>(*τ*, ms)** | **Settling time<br>(ms)** |
|---|---|---|---|---|---|---|---|
| 1 | 0.60 ± 0.04 | 6.1 | ≤ 0.47 | 3.5 ± 1.5 | 30.3 ± 1.6 | 27.3 ± 4.0 | n.r. |
| 3 | 2.38 ± 0.12 | 4.9 | 0.28 ± 0.13 | 1.4 ± 0.5 | 31.0 ± 1.9 | 27.4 ± 3.7 | 83.7 ± 11.0 |
| 5 | 4.15 ± 0.19 | 4.6 | 0.36 ± 0.21 | 1.0 ± 0.2 | 31.8 ± 1.8 | 27.0 ± 3.3 | 83.4 ± 10.0 |
| 10 | 7.69 ± 0.34 | 4.5 | 0.40 ± 0.22 | 0.9 ± 0.2 | 32.8 ± 2.2 | 26.9 ± 3.1 | 82.9 ± 9.1 |
| 18 | 13.13 ± 0.59 | 4.5 | 0.26 ± 0.15 | 0.7 ± 0.1 | 34.3 ± 2.3 | 27.0 ± 2.9 | 82.7 ± 8.5 |
| 35 | 24.75 ± 1.33 | 5.4 | 0.43 ± 0.18 | 0.5 ± 0.1 | 40.8 ± 3.4 | 26.9 ± 2.8 | 82.6 ± 8.5 |
| 61 | 44.19 ± 2.96 | 6.7 | 0.47 ± 0.11 | 0.4 ± 0.1 | 46.2 ± 3.0 | 26.9 ± 2.7 | 82.4 ± 7.9 |

Values are mean ± SD across bolted positions P1–P4. CV denotes spatial coefficient of variation. We use n.r. for estimates that could not be resolved above noise. For THD, ≤ gives the largest value across P1–P4 after substituting the pre-burst 95th-percentile detection limit at unresolved positions. Mechanical delay and settling time are corrected for the 0.63 ms accelerometer group delay.

### 2.6. Spectral purity and waveform fidelity

At each position, we averaged phase-aligned harmonic coefficients across repeats and calculated THD as the root-sum-square amplitude of harmonics 2–4 relative to the fundamental. We centered Z-axis acceleration, normalized it to the fitted fundamental amplitude, and averaged it in 16 bins aligned to the fundamental phase. For the awake-rat comparison at P1, we calculated the root-mean-square (RMS) difference between the awake-rat and cadaver mean waveforms. To compare positions, we averaged the normalized, phase-aligned harmonic fits at each position on a common phase grid and took the largest pairwise RMS difference.

### 2.7. Single-burst temporal metrics

We measured timing from 1 s, 250 Hz cadaver bursts without additional filtering (Figure 3a and Table 1). Mechanical delay ran from TTL onset to the first of two consecutive acceleration samples exceeding 3 SD of baseline (80–5 ms before onset) in the same direction. Rise time was the 10– 90% interval of carrier amplitude from sliding 4 ms sine fits, relative to the steady-state mean.

After subtracting the pre-burst mean, we averaged power in centered 4 ms windows across repeats at each position, converted it to RMS, and normalized it to the steady-state mean. We estimated *τ* as the negative reciprocal of the slope of log RMS between the 80% and 10% downward crossings. Settling time was measured from TTL offset to the first 30 ms interval in which RMS stayed at or below 5%. Table 1 subtracts the 0.63 ms accelerometer group delay from mechanical delay and settling time.

### 2.8. Burst-train analysis

Before each train, we subtracted the mean Z-axis acceleration over the 100 ms pre-train baseline. To quantify interburst carryover, we defined the residual ratio as the peak absolute acceleration in the 4 ms immediately before burst 6 divided by the peak acceleration of burst 5 (25–75 ms after onset; Figure 3b, c).

### 2.9. In vivo validation

The Danish Animal Experiments Inspectorate approved the experiment (license 2022-15-0201-01166), in accordance with EU Directive 2010/63/EU. We analyzed a pilot session in an adult male Long-Evans rat (507 g, Charles River). Under isoflurane anesthesia, we targeted the dorsolateral striatum with a four-shank Neuropixels 2.0 probe (IMEC) [**?**]. The shanks were oriented sagittally, with the most rostral shank at AP +0.9 mm and ML +3.7 mm relative to bregma. We advanced the probe to 4.6 mm below pia mater. After 7 days of recovery, we recorded neural activity on 384 channels at 30 kHz and analyzed all fifteen 2 min blocks. Video review showed no gross movement.

To characterize platform motion at P1, we analyzed 45 isolated 100 ms bursts at 250 Hz per drive setting (5, 18, 35, and 61). We fitted Hann-weighted harmonics 1–4 over 50–90 ms after TTL onset to obtain vertical and lateral displacement and vertical THD (Sections 2.5 and 2.6). We applied the same Hann-weighted fit to 1 s cadaver bursts at all four settings and to the first bursts of five cadaver trains at setting 35 (167 ms gap; Figure 3d).

We applied the residual ratio (Section 2.8) to trailing 4 ms windows after burst offset, using each burst’s peak and a 100 ms pre-burst or pre-train baseline. At each awake-rat drive setting, we calculated the first crossing below 5% separately for each block (Table 2). At setting 35, the highest setting tested in both protocols, we compared the first crossings on the mean curves after isolated awake-rat bursts and the final bursts of five cadaver trains (167 ms gap). We subtracted the 0.63 ms group delay from crossing times.

**Table 2.**
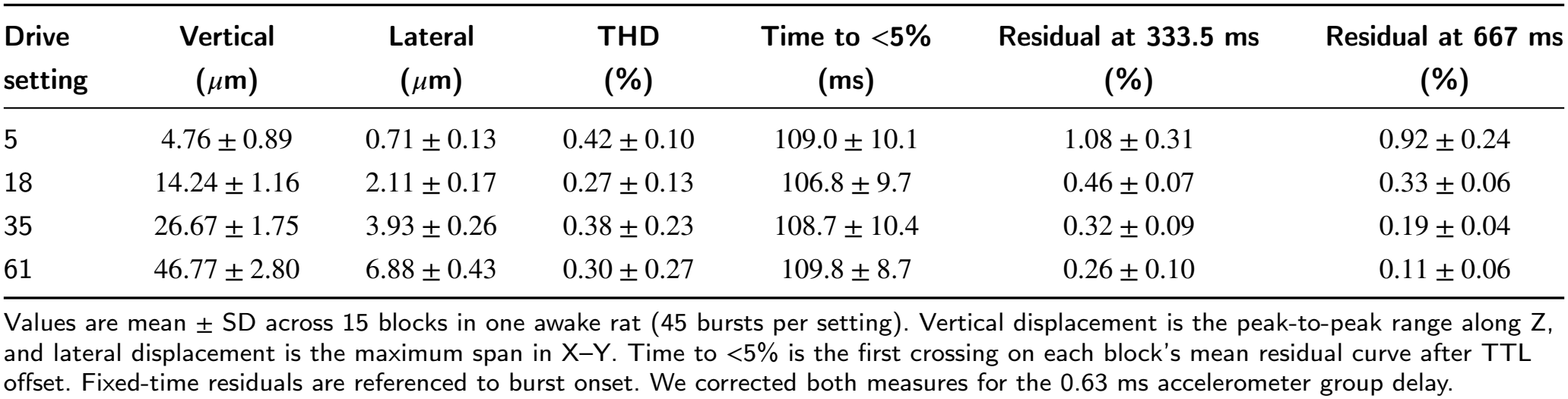
In vivo platform motion at P1 during isolated 100 ms bursts at 250 Hz.

| **Drive setting** | **Vertical<br>(µm)** | **Lateral<br>(µm)** | **THD<br>(%)** | **Time to <5%<br>(ms)** | **Residual at 333.5 ms<br>(%)** | **Residual at 667 ms<br>(%)** |
|---|---|---|---|---|---|---|
| 5 | 4.76 ± 0.89 | 0.71 ± 0.13 | 0.42 ± 0.10 | 109.0 ± 10.1 | 1.08 ± 0.31 | 0.92 ± 0.24 |
| 18 | 14.24 ± 1.16 | 2.11 ± 0.17 | 0.27 ± 0.13 | 106.8 ± 9.7 | 0.46 ± 0.07 | 0.33 ± 0.06 |
| 35 | 26.67 ± 1.75 | 3.93 ± 0.26 | 0.38 ± 0.23 | 108.7 ± 10.4 | 0.32 ± 0.09 | 0.19 ± 0.04 |
| 61 | 46.77 ± 2.80 | 6.88 ± 0.43 | 0.30 ± 0.27 | 109.8 ± 8.7 | 0.26 ± 0.10 | 0.11 ± 0.06 |

Values are mean ± SD across 15 blocks in one awake rat (45 bursts per setting). Vertical displacement is the peak-to-peak range along Z, and lateral displacement is the maximum span in X–Y. Time to <5% is the first crossing on each block’s mean residual curve after TTL offset. Fixed-time residuals are referenced to burst onset. We corrected both measures for the 0.63 ms accelerometer group delay.

At settings 18 and 35, we applied the same decay fit (Section 2.7) to cycle power averaged across the first bursts of five cadaver trains (167 ms gap) or across isolated bursts within each awake-rat block, using 75–95 ms after onset as the steady-state reference.

For isolated awake-rat bursts, we calculated periodograms using a Hann window for the 100 ms before and after burst onset, before preprocessing (Figure 4e) and after global common-median referencing [12] alone. We took the median spectrum across channels for each burst and averaged across bursts in linear power. We expressed the stimulation-to-pre-burst power ratio at 250 Hz in dB.

For spike sorting, we used SpikeInterface [2] to high-pass filter each recording at 300 Hz and apply global common-median referencing before concatenating the recordings. We then sorted spikes across the recordings with Kilosort 4.1.3 [9] and manually curated the units in Phy [13] (Figure 4b).

To test whether stimulation altered spike waveforms, we extracted voltage from 1 ms before to 2 ms after each spike during stimulation and baseline (Figure 4d). Baseline windows began at least 1 s after the preceding TTL offset and ended at least 200 ms before the next onset. We matched spike counts within each block across stimulation and two baseline sets, with a minimum of 30 and a cap of 300 spikes per set per unit across blocks. For amplitude comparisons, we used the channel on each unit’s shank with the largest peak-to-peak amplitude in the average of the two baseline waveforms. On that channel, we expressed the peak-to-peak amplitudes of the mean stimulation and second-baseline waveforms relative to the first baseline. We compared waveform shape with the first baseline using Pearson correlation across up to nine neighboring channels, including the peak channel.

## 3. Results

### 3.1. Amplitude transfer function

Mean peak-to-peak vertical displacement across P1–P4 increased with drive setting at all three frequencies (Figure 1d). At 250 Hz, it increased nearly in proportion to drive setting from 0.60 to 44.19 µm (settings 1–61, power-law exponent 1.02; Table 1) and was largest at every shared setting. Across settings 5–61, displacement ranged from 2.62 to 23.62 *µ*m at 64 Hz and from 0.62 to 5.55 *µ*m at 128 Hz. At 250 Hz, mean lateral displacement increased from 0.05 ± 0.04 to 3.80 ± 3.02 *µ*m and averaged 8.5–8.6% of vertical displacement. The ratio was higher at the ends (P1 and P3, 13.0–15.3%, predominantly along the long axis) than at the sides (P2 and P4, 2.8–2.9%). At P1, the ratio averaged 15.2% across the four settings shared with the awake-rat recordings. Across P1–P4, mean ratios ranged from 10.4% to 11.1% at 64 Hz and from 12.9% to 16.7% at 128 Hz across settings 5–61.

### 3.2. Spatial displacement distribution

Vertical displacement was most uniform at 250 Hz, with a spatial CV of 4.5–6.7% across the four bolted positions at settings 1–61 (Table 1). Across settings 5–61, spatial CV ranged from 15.8% to 17.3% at 64 Hz and from 34.4% to 35.8% at 128 Hz. Figure 2a shows the distribution at setting 35.

**Figure 2:**
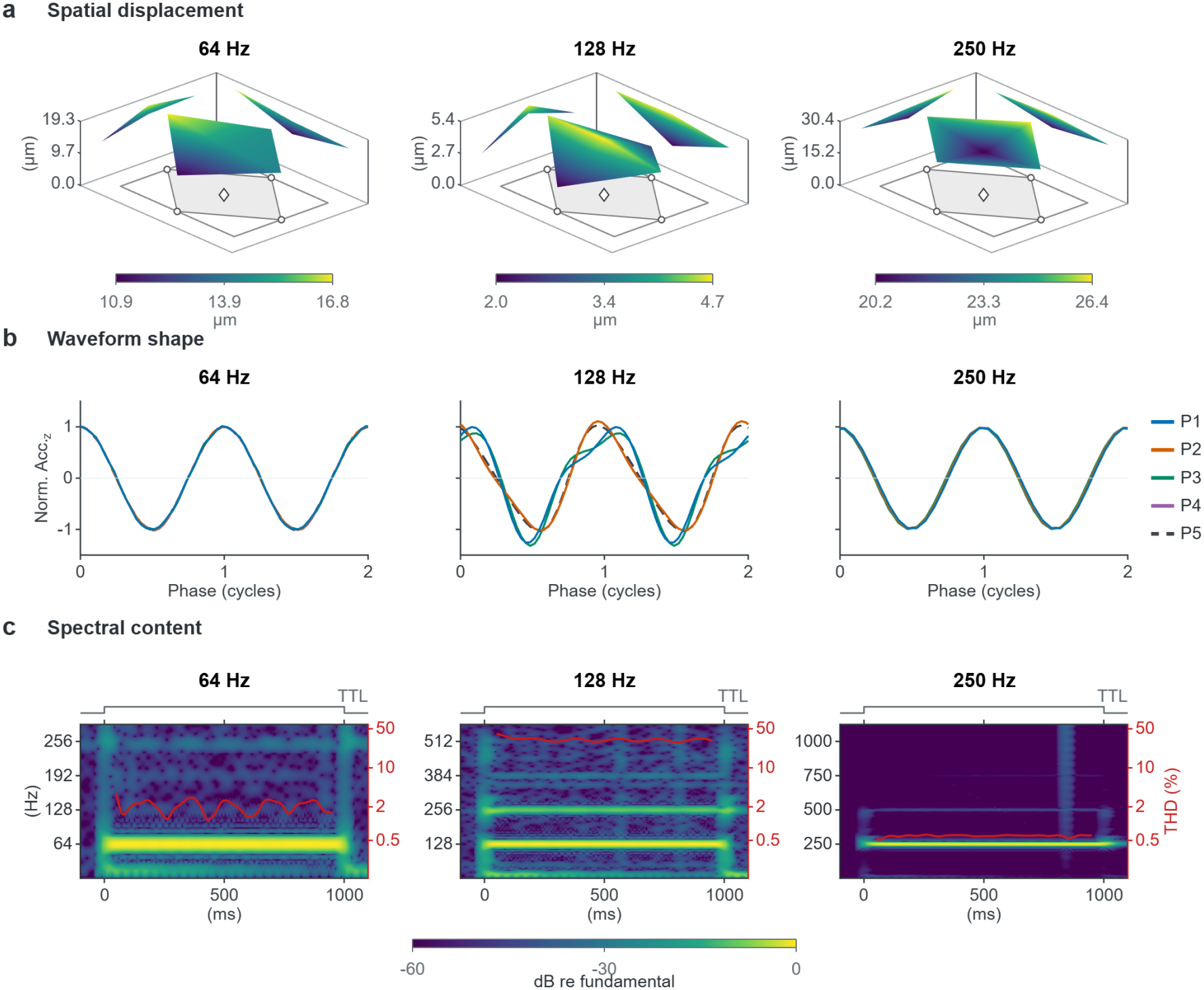
Spatial displacement and waveform fidelity at drive setting 35. **a**, Surfaces show piecewise linear interpolation of mean peak-to-peak vertical displacement at P1–P5 (circles, bolted P1–P4; diamond, taped P5). Wall projections show the min–max surface range along each axis. At 250 Hz, displacement ranged from 23.4 to 26.4 *µ*m across P1–P4 and was 20.2 *µ*m at P5. Spatial CV across P1–P4 was 17.3% at 64 Hz, 35.1% at 128 Hz, and 5.4% at 250 Hz (14.9%, 32.9%, and 9.8% across P1–P5). **b**, Phase-aligned, normalized mean Z-axis acceleration across P1–P5 (P5 dashed), repeated over two cycles. **c**, Representative single-burst spectrograms at 64, 128, and 250 Hz. The 128 Hz example shows a second harmonic at 256 Hz. Top traces mark the TTL pulse. Spectrograms and windowed THD (red) use 100 ms Hann windows at 5 ms steps. Sampling a steady harmonic waveform at the recorded timestamps reproduced the vertical streak near 850 ms in the 250 Hz spectrogram. All panels show rat-cadaver calibration data.

### 3.3. Spectral and waveform fidelity

At 250 Hz, mean steady-state THD across P1–P4 ranged from 0.26% to 0.47% at drive settings 3–61, with an upper bound of 0.47% at setting 1 (Table 1). Across settings 5–61, mean THD ranged from 1.3% to 13.0% at 64 Hz and from 16.4% to 35.6% at 128 Hz.

Waveforms also varied least across positions at 250 Hz. Across settings 5–61, the largest pairwise RMS difference among P1–P5 ranged from 0.8% to 1.7% of the fundamental amplitude at 250 Hz, from 1.8% to 18.9% at 64 Hz, and from 22.9% to 50.7% at 128 Hz. Figure 2b, c shows representative waveforms and spectra at setting 35.

### 3.4. Temporal dynamics and burst separation

For 1 s cadaver bursts at 250 Hz, increasing the drive setting from 1 to 61 reduced mean mechanical delay across P1–P4 from 3.5 to 0.4 ms and increased mean rise time from 30.3 to 46.2 ms (Table 1). Mean decay constants (*τ*) ranged from 26.9 to 27.4 ms. Mean settling time ranged from 82.4 to 83.7 ms at settings 3–61 and was unresolved at setting 1 because of pre-burst noise.

In cadaver trains, residual vibration decreased with interburst gap at all positions and drive settings (Figure 3b, c). All 75 trains exceeded 5% at the 66.67 ms gap (minimum 6.4%), and all 75 fell below 5% at 167 ms (maximum 2.1%). At each position, mean residual ratios varied by at most 2.2 percentage points across settings 3, 18, and 35. Averaged across settings, P1 had the highest mean ratio among the bolted positions at gaps of 27.5–66.67 ms.

Across the four shared settings at P1, mean vertical displacement differed by at most 3.5% between the awake rat and cadaver over 50–90 ms after onset, and mean waveforms differed by 1.4–5.2% RMS relative to the fundamental. In the awake rat, lateral displacement ranged from 0.71 to 6.88 *µ*m. Displacement was 14.7–14.9% of vertical displacement along the long chamber axis and 0.7–0.9% along the short axis. Mean THD was ≤0.42% at all four settings (Table 2).

At setting 35, the mean residual curve first fell below 5% at 95.4 ms after the final burst of cadaver trains and at 107.4 ms after isolated bursts in the awake rat (Figure 3d shows recovery in the awake rat). The individual awake-rat block curves crossed at 108.7 ± 10.4 ms at that setting. Across the four settings, mean block crossing times ranged from 106.8 to 109.8 ms after offset. For matched 100 ms bursts at settings 18 and 35, *τ* was 28.5 and 28.2 ms in the cadaver and 32.7 ± 3.1 and 33.1 ± 3.1 ms in the awake rat, respectively. Mean residual ratios ranged from 0.26% to 1.08% at 333.5 ms and from 0.11% to 0.92% at 667 ms after burst onset (Table 2).

**Figure 3:**
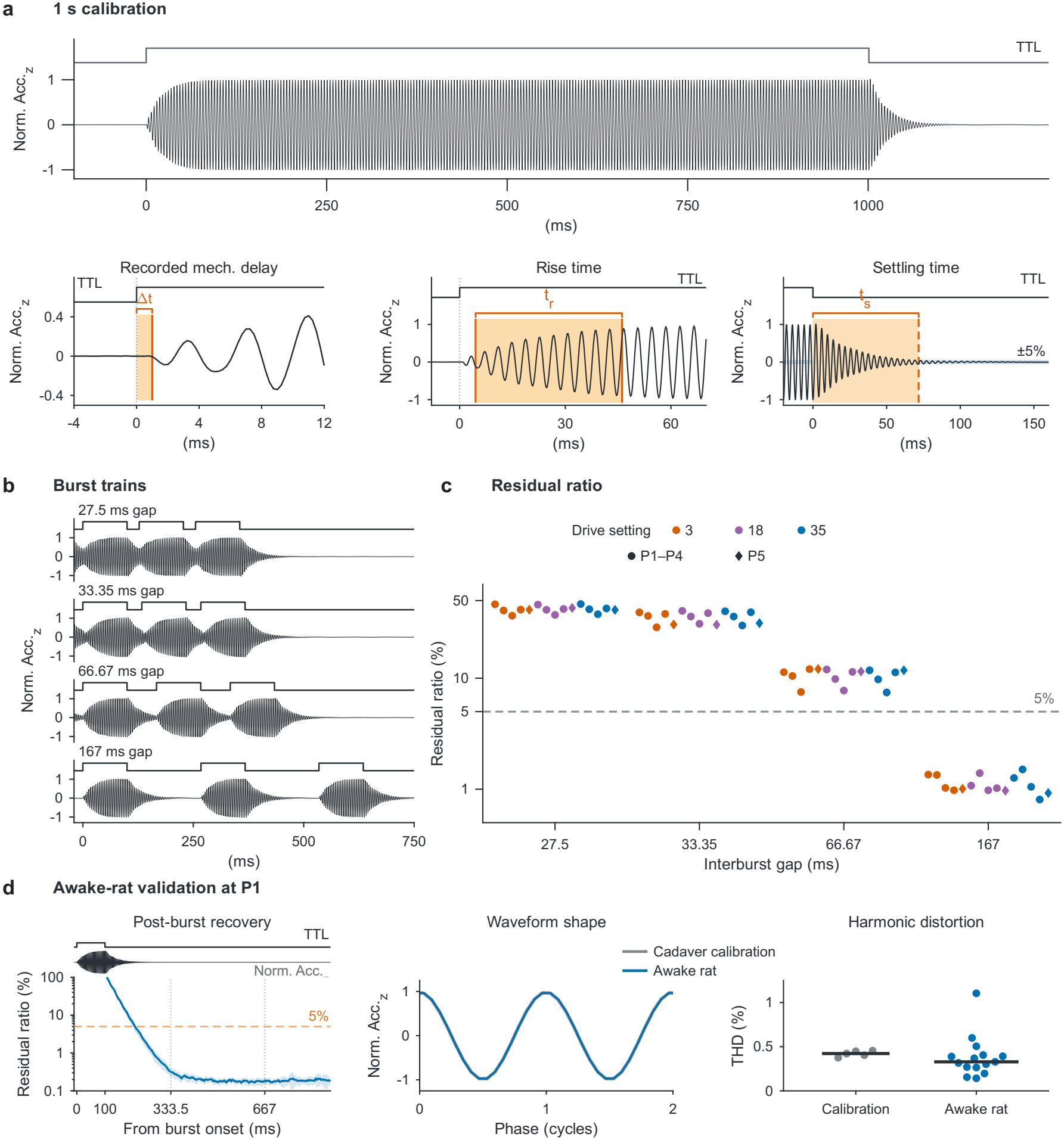
Temporal response, burst separation, and validation in the awake rat at 250 Hz. **a**, Representative 1 s cadaver burst at drive setting 35, normalized to steady-state amplitude. Insets show recorded mechanical delay (Δ*t*), rise time (*t*_*r*_), and settling time (*t*_*s*_). **b**, Bursts 4–6 of cadaver trains at drive setting 35, aligned to burst-4 onset and normalized to the burst-5 peak. **c**, Residual ratios for drive settings 3, 18, and 35 at each interburst gap. Each point averages five trains at one position (circles for bolted P1–P4 and diamonds for taped P5). **d**, Platform motion at P1 during 100 ms bursts at setting 35. Left, example acceleration and TTL traces in the awake rat above the mean residual ratio (±1 SD across 15 block means, three isolated bursts per block). Middle, phase-aligned mean waveforms normalized to the fundamental for the awake rat and the first burst of each of five cadaver trains (167 ms gap). Right, THD for the five cadaver bursts and 15 awake-rat block means. Bars mark medians.

### 3.5. Compatibility with electrophysiological recordings

We curated 128 units across 15 recording blocks in one awake rat (Figure 4b). Among the 91 units meeting the spike-count criterion, the median peak-to-peak amplitude ratio was 1.00 both during stimulation (interquartile range [IQR] 0.98–1.02) and in the baseline control (IQR 0.99– 1.01; Figure 4d). Median multichannel waveform correlation was 0.99 in both comparisons (stimulation IQR 0.98–0.99, control IQR 0.98–1.00). At drive setting 61, stimulation increased pooled 250 Hz power by 3.1 dB (2.5 ± 2.9 dB across blocks; Figure 4e). Common-median referencing reduced the increase to 0.5 dB (0.5 ± 0.9 dB across blocks). After re-referencing, pooled changes at settings 5–35 ranged from −0.2 to 0.2 dB.

**Figure 4:**
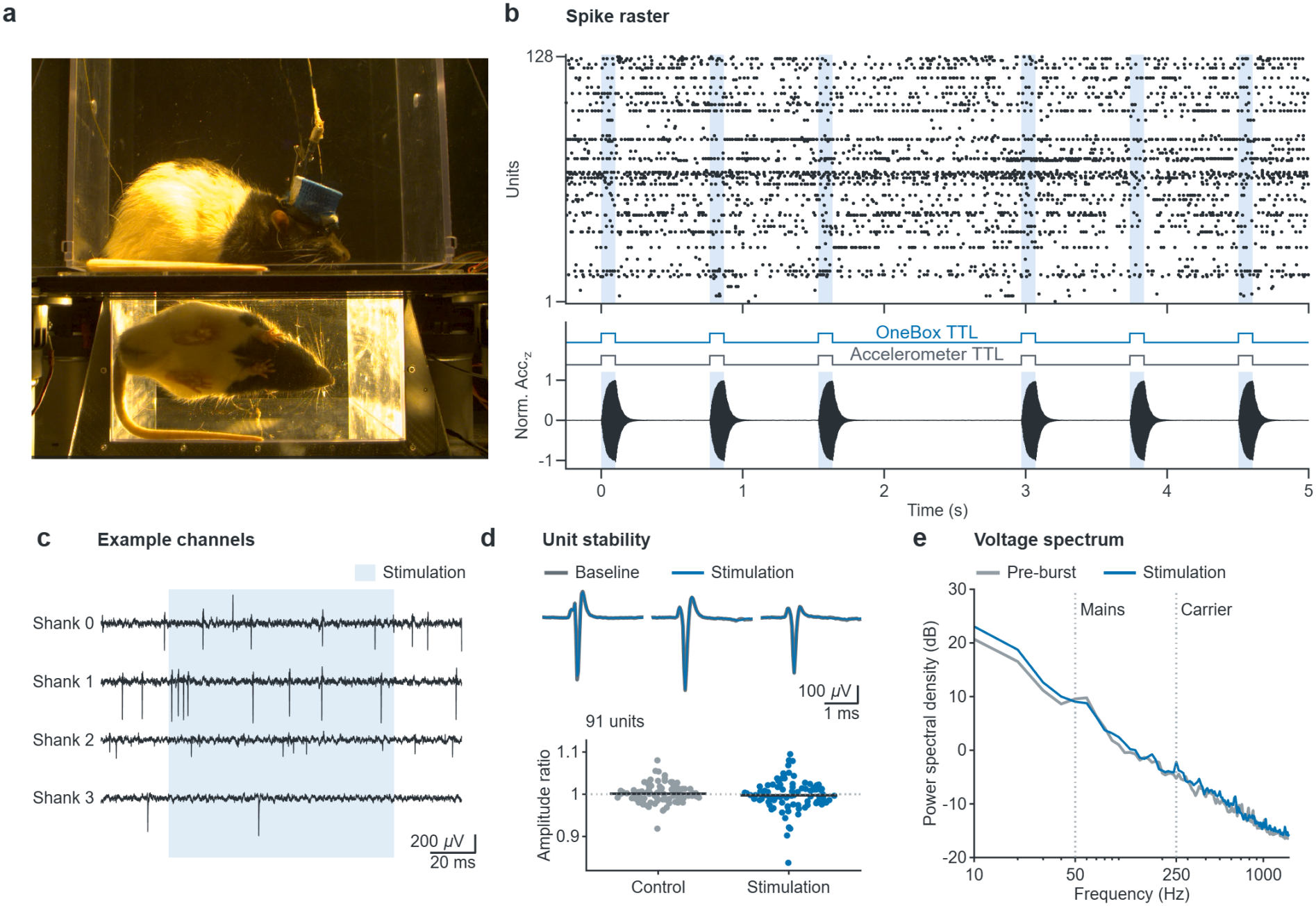
Neuropixels recordings during vibrotactile stimulation in an awake rat. **a**, Lateral and ventral view of the implanted rat in the chamber. **b**, Depth-ordered spike raster of 128 units with normalized Z-axis acceleration at P1 and TTL markers from both acquisition systems during six 100 ms bursts at drive setting 18. **c**, Example voltage traces (one channel per shank, 150 Hz high-pass, without common-median referencing) aligned to 100 ms bursts at drive setting 61; shanks 0–2 show the same burst, and shank 3 shows a separate burst. **d**, Top, mean spike waveforms during baseline (Baseline) and stimulation (Stimulation) of three example units. Bottom, peak-to-peak amplitude ratios for 91 units. For each unit, we divided the peak-to-peak amplitude of the second baseline (Control) or stimulation (Stimulation) mean waveform by that of the first baseline mean waveform. Bars mark medians. **e**, Wideband voltage power spectral density (dB re 1 *µ*V^2^/Hz) before offline filtering or common-median referencing across 45 isolated bursts at drive setting 61, comparing the 100 ms immediately before each burst (Pre-burst) with the 100 ms starting at onset (Stimulation). All data are from fifteen 2 min blocks in one rat.

## 4. Discussion

We built and calibrated a chamber for 250 Hz vibrotactile stimulation during neural recordings in awake rats. Of the three frequencies tested, 250 Hz gave the largest vertical displacement range, lowest lateral-to-vertical displacement ratio, lowest harmonic distortion, and highest spatial uniformity. In the awake rat, common-median referencing without high-pass filtering reduced the stimulation-related increase in 250 Hz power. After preprocessing for spike sorting, waveforms from the 91 analyzed units were similar between stimulation and baseline in amplitude and shape.

The calibration shows how the platform response shapes the delivered stimulus. At 64 and 128 Hz, the lowest settings approached the noise floor, whereas at 250 Hz (within the sensitivity range of Pacinian afferents [15, 17]), the platform delivered nearly sinusoidal vertical motion across P1–P4, with lateral motion concentrated along the chamber’s long axis at the platform ends.

At P1, waveforms were similar under the cadaver and awake-rat loads across the four shared settings, and lateral displacement was about 15% of vertical displacement under both loads. For matched 100 ms bursts, the decay constant *τ* was slightly longer in the awake rat at both settings tested. Vertical displacement increased with drive setting in all 15 blocks. At a fixed setting, the block-to-block SD was 6–19% of the mean (Table 2). Concurrent accelerometry captured this variation and provided a measure of delivered displacement for each recording block.

In the 1.5 Hz clinical vCR protocol, each fingertip receives one 100 ms burst per active 667 ms cycle [10]. We assessed recovery after isolated bursts at half a cycle (333.5 ms) and one full cycle (667 ms) after onset, corresponding to repetition rates of 3 and 1.5 Hz. In the awake rat, mean time to below 5% residual acceleration at P1 ranged from 107 to 110 ms after offset. Mean residual acceleration at P1 was at most 1.08% of burst peak at 333.5 ms and 0.92% at 667 ms after onset, indicating little residual motion at either spacing (Table 2).

Rodent setups using anesthesia or head fixation can deliver localized, broadband stimulation to whiskers or a single limb [3, 5, 7]. In freely moving mice, accelerometry has tracked manually generated surface vibrations [17]. Our chamber combines programmable 250 Hz stimulation, continuous platform accelerometry, and neural recordings in unrestrained rats.

We calibrated one chamber under a static 370 g cadaver load and tested one awake rat at P1, which had the highest mean carryover among bolted positions at the three shorter cadaver-train gaps. We measured the five positions sequentially, with a different mounting method and substrate at P5. Mechanical coupling to the vibrating floor can vary with posture, and the ventral mirror permits video monitoring of paw contact (Figure 4a). The actuators also produce audible 250 Hz sound, so studies of sensory responses should consider acoustic masking or sham controls.

The four actuators share one drive signal and move a single platform. The chamber therefore controls the timing of whole-platform stimulation but cannot deliver the sequential, site-specific stimuli used in vCR. A future design could combine mechanically decoupled contact plates, each with its own drive channel and accelerometer, with paw tracking from the ventral view. The calibration and recording-compatibility tests described here could then assess stimulus delivery at each plate.

The chamber enables calibrated, temporally patterned 250 Hz vibrotactile stimulation with synchronized accelerometry and neural recordings in awake rats.

## Declaration of generative AI and AI-assisted technologies in the manuscript preparation process

During the preparation of this work, the authors used Google Antigravity and OpenAI Codex to improve the readability of the manuscript and refine the accompanying analysis code. The authors reviewed and edited the content as needed and take full responsibility for the published work.

## Acknowledgements

We thank the Niels Bohr Institute Workshop for help with the manufacture of the vibrotactile chamber.

## Data availability

The chamber firmware, CAD assembly, component list, and accelerometer analysis code for this study are available at https://github.com/BergLab/Vibrotactile-Chamber. Data supporting the findings of this study are available from the corresponding author upon reasonable request, as the *in vivo* recordings form part of an ongoing study.

## CRediT authorship contribution statement

**R. J. F. Sørensen:** Conceptualization, Methodology, Software, Formal analysis, Investigation, Data curation, Writing – original draft, Visualization. **Maja C. Damgaard:** Investigation, Data curation, Visualization, Writing – review & editing. **Hangjing Gu:** Investigation, Data curation. **Peter A. Tass:** Conceptualization, Writing – review & editing. **Rune W. Berg:** Conceptualization, Supervision, Resources, Funding acquisition, Project administration, Writing – review & editing.

